# Architectural Exploration by Freshwater Blackworms: Worms in 10 Downing Street

**DOI:** 10.64898/2026.11.24.763833

**Authors:** Andrew Adamatzky, Anna Nikolaidou, Alessandro Chiolerio, Georgios Ch. Sirakoulis

## Abstract

Architectural environments are designed for humans yet are also inhabited and traversed by a wide variety of non-human organisms. Understanding how simple organisms explore human-designed spaces may therefore provide insights into the relationship between biological behaviour and architectural geometry. We investigated the exploration of a planar architectural environment, derived from the historical floor plan of 10 Downing Street, by freshwater blackworms (*Lumbriculus variegatus*). Worm movements were recorded in the presence and absence of a food source and analysed using occupancy heatmaps constructed from multiple experimental trials. From these heatmaps we derived mean occupancy, variance, probability occupancy, spatial entropy, and path-consistency maps. The analyses revealed non-uniform exploration patterns, with activity concentrated in a small number of highly connected regions of the architectural layout. The presence of food redistributed exploratory activity but did not fundamentally alter the overall spatial organisation of exploration. The results indicate that simple organisms preferentially occupy topologically central regions of architectural environments and provide a quantitative framework for studying biological interactions with human-designed spaces.

## 1. Introduction

Exploration of unfamiliar environments is a fundamental behavioural process shared by organisms ranging from microorganisms to humans [5, 7, 6, 19, 9, 14, 24, 13, 8]. Through exploration, living systems acquire information about the spatial structure of their surroundings, locate resources, avoid hazards, and establish movement patterns. The distribution of exploratory activity within an environment is influenced by locomotion, sensory perception, behavioural strategies, and environmental geometry. These factors interact to shape how organisms move through and occupy space. Understanding such interactions is important not only for behavioural biology but also for robotics, architecture, and the broader study of organism–environment relationships.

Architectural environments represent a particularly interesting class of spatial systems [18, 10, 23, 16]. Buildings are composed of interconnected rooms, corridors, junctions, and enclosed spaces that constrain movement and channel exploration. Considerable effort has been devoted to understanding how humans navigate and utilise architectural spaces, with applications ranging from building design and evacuation planning to autonomous navigation and robotics [20, 15, 21, 11]. However, much less is known about how non-human organisms explore environments whose geometry is derived from architectural layouts rather than natural habitats.

The study of exploration in architecturally structured environments is closely related to the classical maze problem. Mazes have long served as experimental and theoretical models of navigation, spatial search, and decision-making in mathematics, computer science, robotics, and behavioural biology. Most maze studies focus on discovering routes connecting specific locations or identifying shortest paths between start and target positions. In contrast, architectural environments provide an opportunity to investigate a broader question: how exploratory activity is distributed throughout a complex spatial structure and how environmental geometry shapes patterns of movement and occupancy. Rather than treating the environment as a problem to be solved, one may regard it as a habitat to be explored.

A growing body of work has demonstrated that navigation and exploration can emerge from relatively simple physical, chemical, and biological processes. Studies with reaction–diffusion media, slime moulds, plant roots, fungi, and other living systems have shown that complex spatial behaviours may arise without centralised control or explicit spatial representations [2]. Such observations suggest that interactions between an organism and its environment can themselves generate organised patterns of exploration.

Previous investigations have shown that medicinal leeches exhibit reproducible patterns of exploration in geometrically constrained environments, including both simplified corridor-and-room structures and floor-plan representations of real buildings [4, 1]. Exploration was found to be strongly influenced by environmental geometry, with activity concentrating near corners, junctions, and highly connected regions of the layout. These studies suggested that complex spatial exploration can emerge from local interactions between body mechanics, tactile sensing, and environmental structure without requiring sophisticated cognitive representations of space.

In contrast to predatory leeches, blackworms are detritus-feeding aquatic annelids that actively forage for food and exhibit pronounced responses to chemical signals in their surroundings [22, 28, 17]. Owing to their versatility, they have become a widely used model organism in studies of behaviour, physiology, toxicology [12, 26], and biochemistry [25], as well as in educational applications [27]. Their small body size, straightforward husbandry requirements, and persistent exploratory activity make them particularly suitable for laboratory investigations of spatial navigation. The use of blackworms therefore allows us to extend previous studies of annelid exploration in structured environments by examining how a foraging organism distributes its activity within an architectural space and responds to the presence of a centrally located resource.

In the present study, we investigate how freshwater blackworms explore a planar representation of a human-occupied architectural environment. Rather than focusing on shortest-path finding or maze solving, we analyse the spatial distribution of exploratory activity using occupancy heatmaps and statistical descriptors of space utilisation. We quantify mean occupancy, variance, probability occupancy, entropy, and path consistency, and compare exploration patterns in the presence and absence of a food source. The food source is not considered as a navigation target but rather as a controlled perturbation that enables us to examine how local environmental cues influence the global distribution of exploratory activity. The results provide a quantitative characterisation of exploration dynamics in a simple annelid and contribute to a broader understanding of how biological organisms perceive and interact with architecturally structured environments.

The historical floor plan of 10 Downing Street was selected because it provides a complex yet interpretable architectural environment composed of rooms of different sizes connected by corridors, junctions, and transition zones. The layout contains multiple levels of spatial connectivity, including highly connected central regions and more peripheral chambers, making it suitable for investigating how environmental geometry influences exploration behaviour. In addition, the floor plan is well documented, readily available in the public domain, and sufficiently familiar to readers to facilitate interpretation of the resulting occupancy patterns. The study is not concerned with the historical or political function of the building; rather, the floor plan serves as a representative example of a complex human-designed architectural structure.

## 2. Methods

We used the historical architectural layout of ground floor Nos. 10, 11 and 12 Downing Street buildings downloaded from British History Online, a digital archive of primary and secondary content relating to British and Irish history, and histories of the British empire and foreign relations (https://www.british-history.ac.uk/) (Fig. 1a). This layout was chosen because it combines a large number of interconnected rooms with substantial variation in spatial connectivity while remaining sufficiently compact for laboratory implementation. Such characteristics make it an attractive model system for studying the relationship between architectural topology and biological exploration. The templates were converted to vector format (Fig. 1b) and printed using PLA (Fig. 2ab). We used Freshwater Blackworms (*Lumbriculus variegatus*), Blades Biological Ltd (https://blades-bio.co.uk/), about one week old. PLA templates were placed in 120*×*120 mm sterile square Petri dishes and filled with tap water. The worms were always placed in the Petri dish outside the template and entered the maze through the openings (doors). We have conducted two sets of experiments: (1) templates have no food sources (Fig. 2a), 13 experiments, and (2) food source, dog food pellets (Arkwrights Complete with Beef Dry Dog Food, Gilbertson & Page Ltd, https://www.gilpa.co.uk/) placed in locations shown in (Fig. 2b), 12 experiments. Images were acquired at one-minute intervals using a Fujifilm FinePix S6000 camera [3]. Video recordings were converted into sequences of grayscale images.

**Figure 1:**
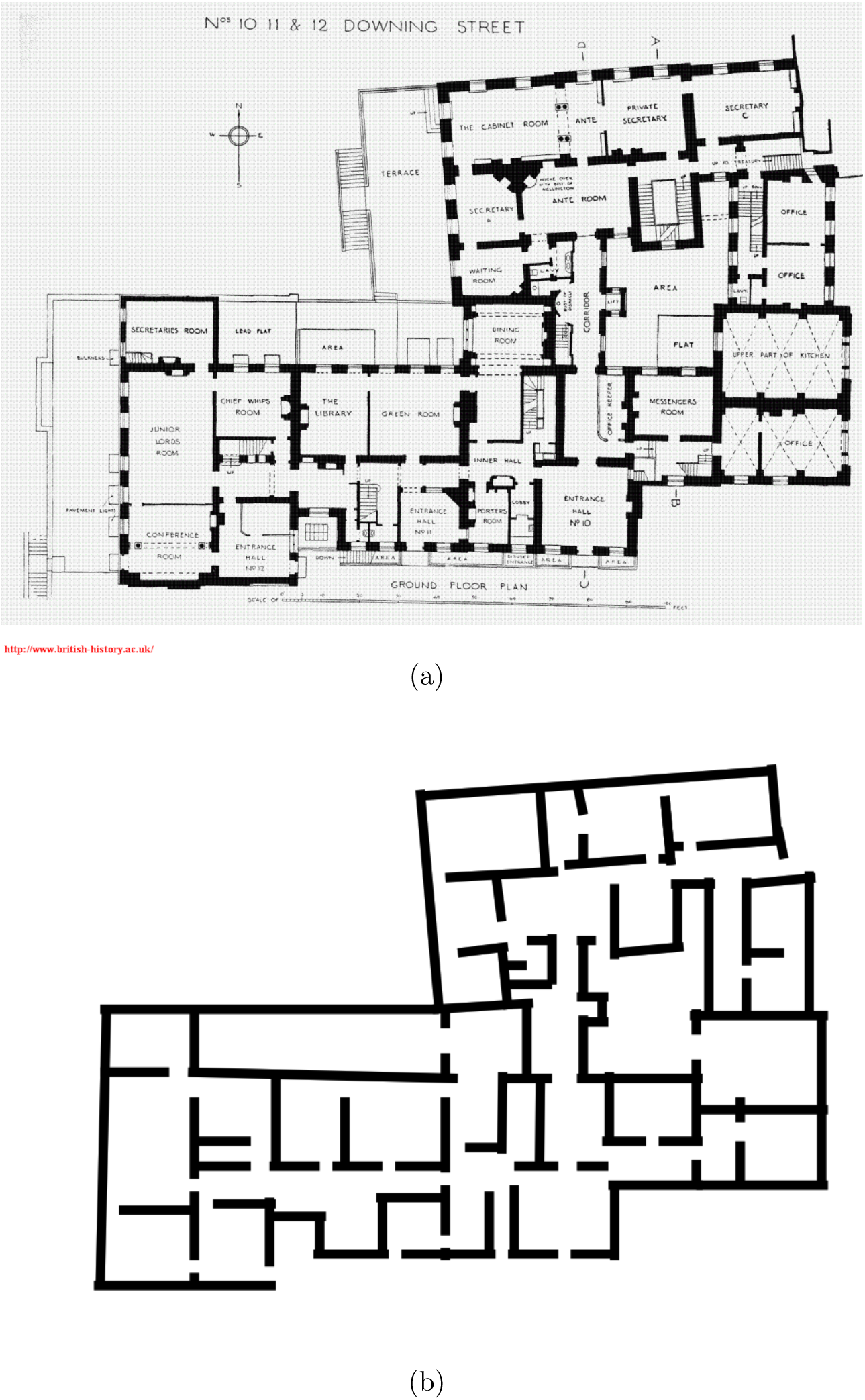
Geometrically constrained space used for the experiments. (a) Outline of the ground floor of Nos. 10, 11, and 12 Downing Street; the outlines are historical and may not reflect the modern layout. (b) Scheme created for 3D printing.

**Figure 2:**
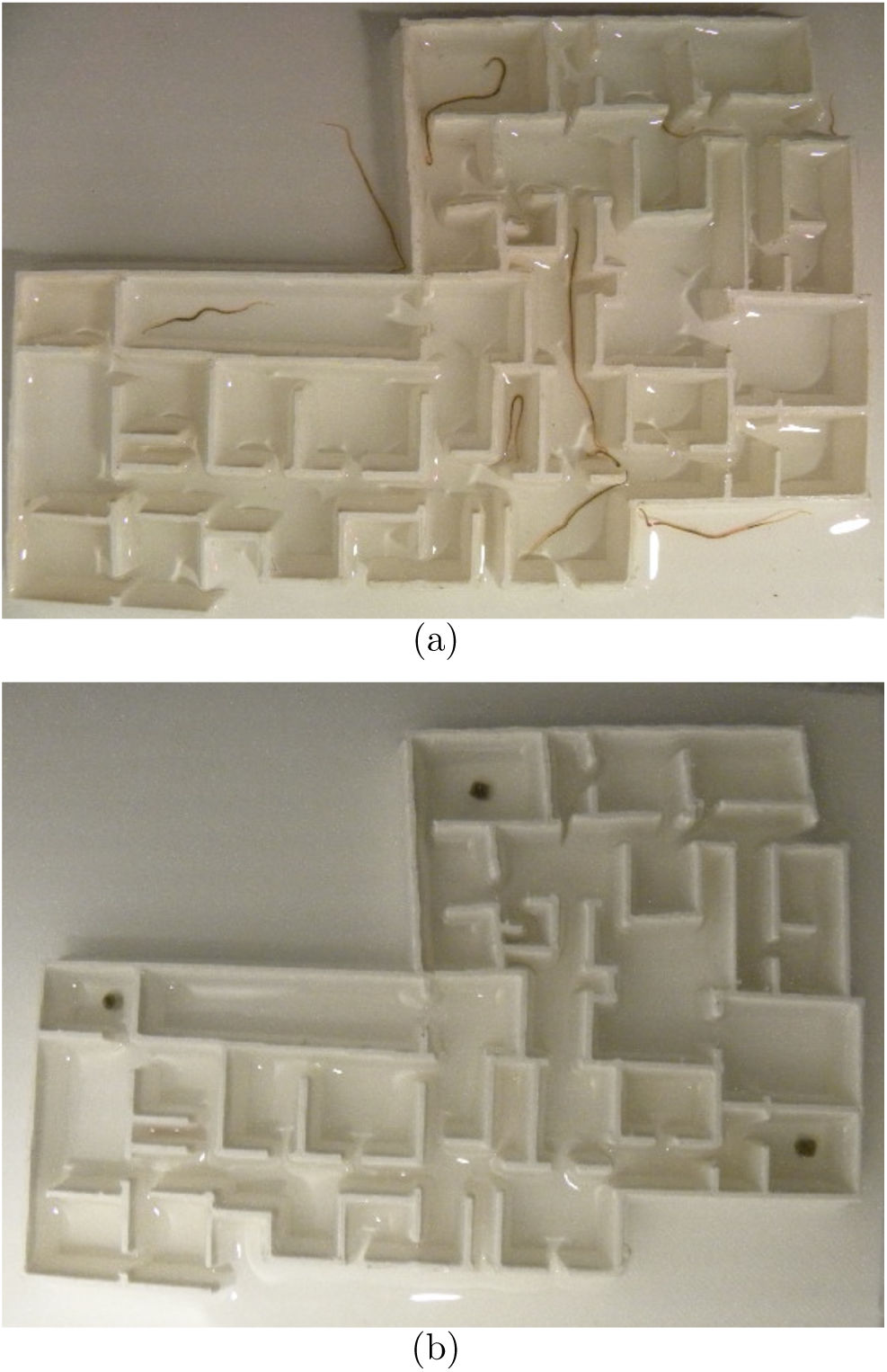
Geometrically constrained space used for the experiments. (a,b) Printed templates: without food attractants (a) and with food attractants (b); the position of the food source is shown explicitly.

Video processing and quantitative analyses were performed using custom software written in Processing (modified from the software we have done in [4, 1]) with satisfactory detection of worms (Fig. 3). Scientific visualisations and statistical summaries were generated using Matplotlib. Occupancy heatmaps were computed by integrating worm detections over all frames of each time-lapse recording. Heatmap registration, scaling, and aggregation across experiments were performed using custom Python routines developed specifically for this study.

**Figure 3:**
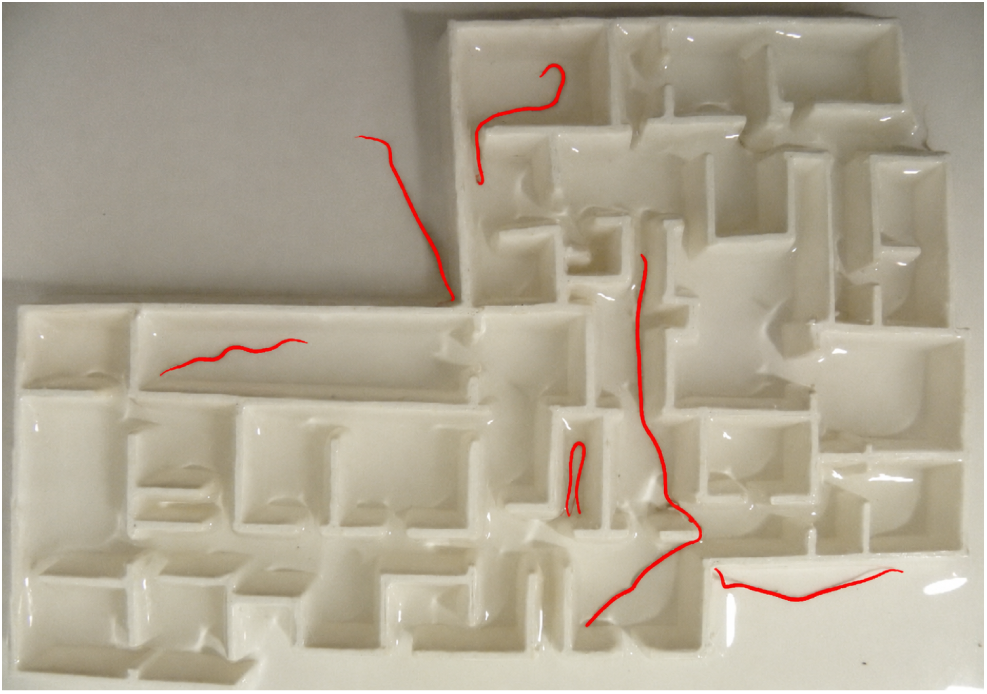
Example of automated worm detection. Detected worms are highlighted in red.

The dataset consists of multiple experimental runs in which worms were allowed to explore an architectural layout. Video recordings were converted into trajectory heatmaps representing the spatial frequency of worm presence during each experiment. Each heatmap therefore represents the spatial distribution of worm activity integrated over time.

To enable comparison between experiments of different duration, each heatmap was normalised by its total occupancy:

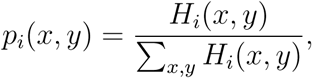

where *H_i_*(*x, y*) denotes the raw occupancy heatmap obtained from experiment *i*. The normalised map *p_i_*(*x, y*) can be interpreted as the probability of finding a worm at location (*x, y*) during experiment *i*. All subsequent analyses were performed using the normalised heatmaps.

By combining heatmaps from independent runs, we obtained a statistical description of spatial navigation behaviour in the maze. The mean occupancy map describes the average spatial distribution of worm activity:

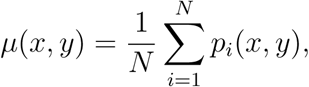

where *N* is the number of experiments.

The variance map measures variability of spatial activity between runs:

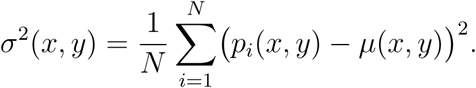

High variance indicates locations where navigation behaviour differed substantially among experiments.

The probability occupancy map represents the overall probability density of occupancy:

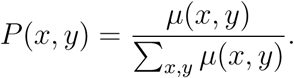

Since the individual heatmaps were normalised before averaging, *P* (*x, y*) may be interpreted as the probability of observing a worm at location (*x, y*).

To quantify reproducibility of route usage, a binary visitation map was constructed for each experiment:

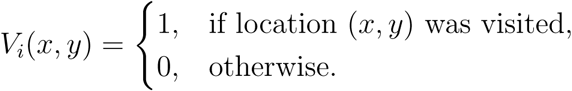

Path consistency was then defined as

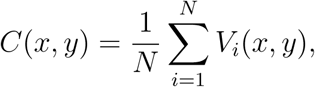

which corresponds to the fraction of experiments in which a given location was visited. Values of *C* range from 0 (never visited) to 1 (visited in every experiment).

Spatial entropy was calculated from the visitation probability:

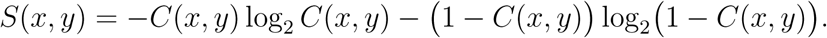

Entropy is measured in bits and quantifies behavioural uncertainty. Entropy approaches zero for locations that are either always visited or never visited, and reaches a maximum of one bit when a location is visited in approximately half of the experiments.

To compare navigation patterns between the food and no-food conditions, difference maps were constructed by subtracting the corresponding mean occupancy maps:

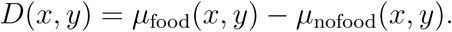

Positive values indicate locations occupied more frequently in the presence of food, whereas negative values indicate locations used preferentially in the absence of food.

## 3. Results

A total of 25 experiments were analysed, including 13 trials performed without food attractants and 12 trials performed in the presence of food. Experimental durations ranged from 8.3 to 30.0 h, with a mean duration of approximately 22 h. The combined dataset represents approximately 18.6 days of cumulative observation time. Statistical maps were constructed from the complete set of occupancy heatmaps to characterise spatial exploration patterns across experiments.

Occupancy heatmaps were generated by integrating worm detections over the duration of each experiment, an example is shown in Fig. 4. Each heatmap therefore represents the cumulative spatial distribution of worm activity within the maze. Regions of higher intensity correspond to locations where worms spent more time, whereas low-intensity regions indicate infrequent visitation.

**Figure 4:**
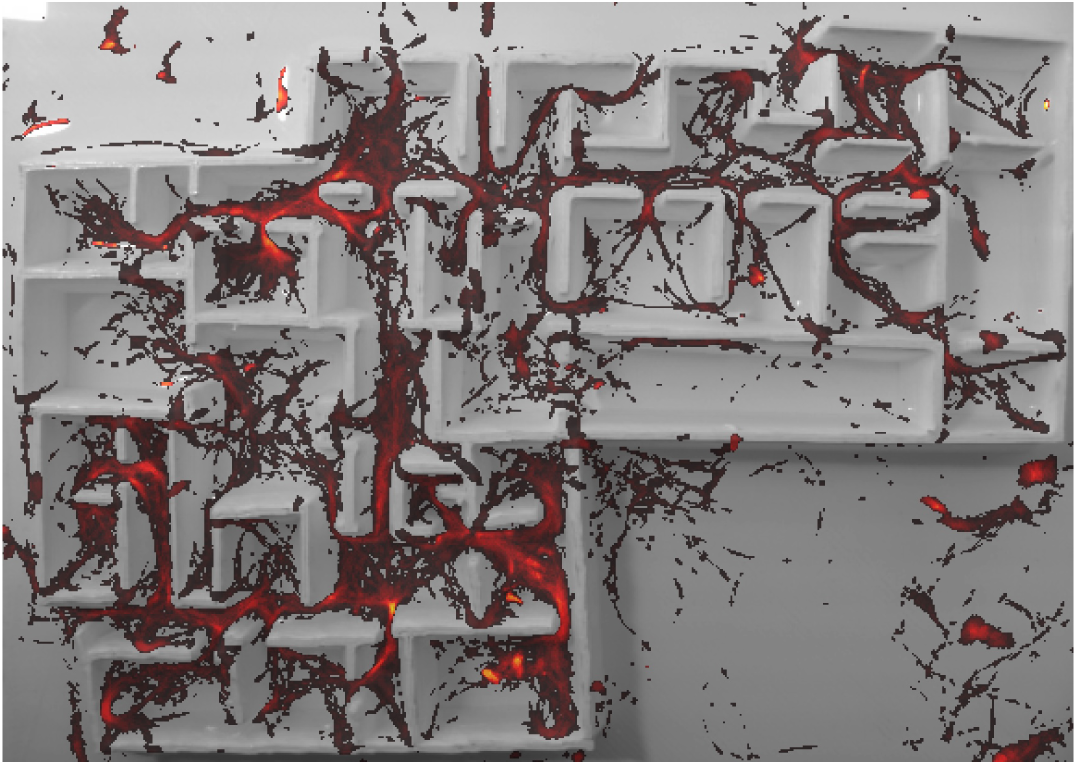
Example of a heatmap derived from a single experiment.

Visual inspection of individual heatmaps revealed that worm movement was not uniformly distributed throughout the maze. Instead, activity was concentrated along a subset of corridors and around major junctions. Several corridors were repeatedly traversed, producing elongated regions of high occupancy, while some rooms and peripheral regions were visited only rarely. These observations suggest that worm exploration was structured by the geometry of the maze rather than being purely random.

The heatmaps also reveal substantial variability between experiments. Although individual trajectories differed, common spatial patterns emerged, indicating the presence of preferred routes through the maze. To quantify these patterns, heatmaps from independent experiments were combined to produce spatial statistical maps describing occupancy, variability, entropy, and path consistency.

In cases of no-food conditions, the mean occupancy map reveals the average spatial distribution of worm activity across all experiments conducted without food attractants (Fig. 5a). Occupancy was concentrated within a subset of corridors, indicating that exploration was not uniformly distributed throughout the maze. Several regions were repeatedly traversed, forming a backbone of preferred routes. In the presence of food attractants, the mean occupancy map exhibited a more structured spatial distribution (Fig. 5b). Occupancy became concentrated along corridors connecting the maze entrance region with the food location, suggesting preferential use of specific routes.

**Figure 5:**
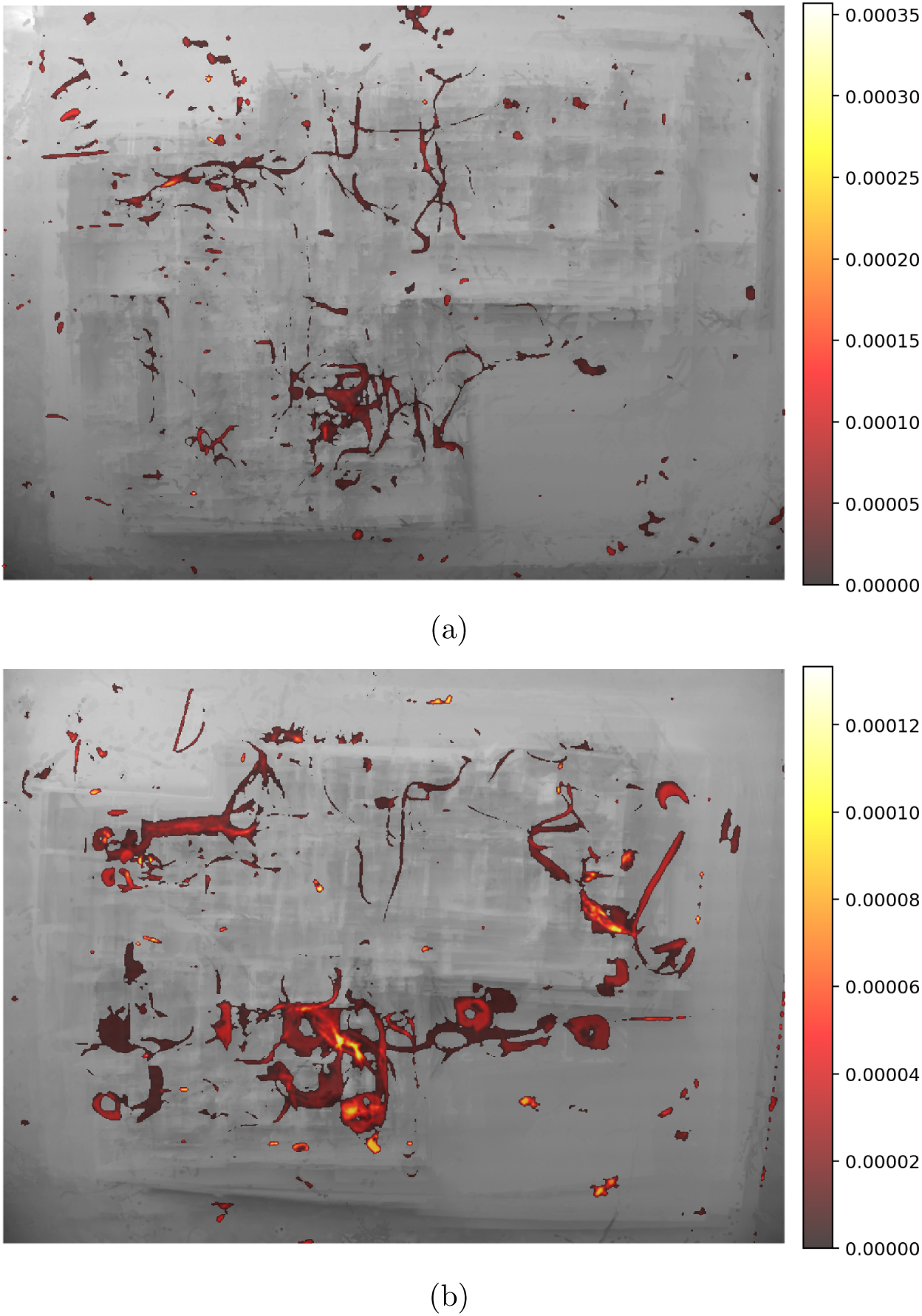
Mean occupancy map: (a) without food/attractants, (b) with food/attractants. Colour intensity represents the average normalised occupancy probability of each location across all experiments.

In cases of no-food experiments, the variance map highlights locations where navigation behaviour differed between experiments (Fig. 6a). Variability was concentrated near corridor intersections and room entrances, whereas straight corridors exhibited comparatively low variance. This pattern suggests that behavioural decisions were primarily associated with maze junctions. The variance map derived from experiments where food attractants are present indicates that behavioural variability remained localized near decision points, but the overall distribution of activity became more focused than in the no-food condition (Fig. 6b). This reduction in spatial dispersion is consistent with attraction towards the food source.

**Figure 6:**
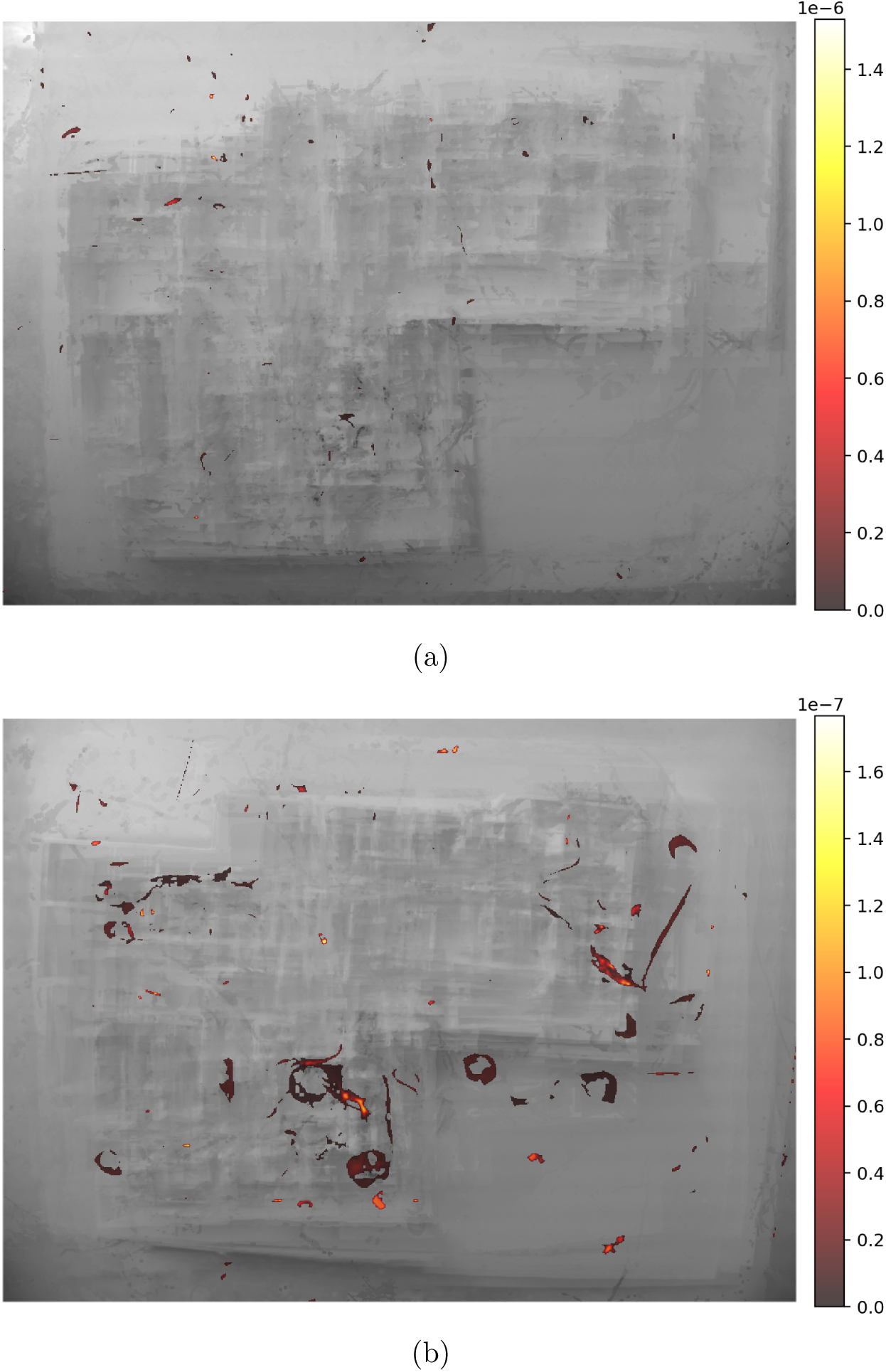
Variance map: (a) without food/attractants, (b) with food/attractants. Colour intensity represents the variance of normalised occupancy probabilities across experiments. Higher values identify locations where worms exhibited greater inter-experimental variability, while lower values correspond to regions used consistently across runs.

When worms explore space without food attractants, the probability occupancy map represents the normalized likelihood of observing worms at each location (Fig. 7a). High-probability regions correspond to corridors frequently visited across experiments, while low-probability regions indicate locations explored only occasionally. The probability occupancy map of food-attractant experiment revealed an increased likelihood of occupancy along routes leading toward the attractant (Fig. 7b). Regions distant from these routes exhibited reduced occupancy probabilities.

**Figure 7:**
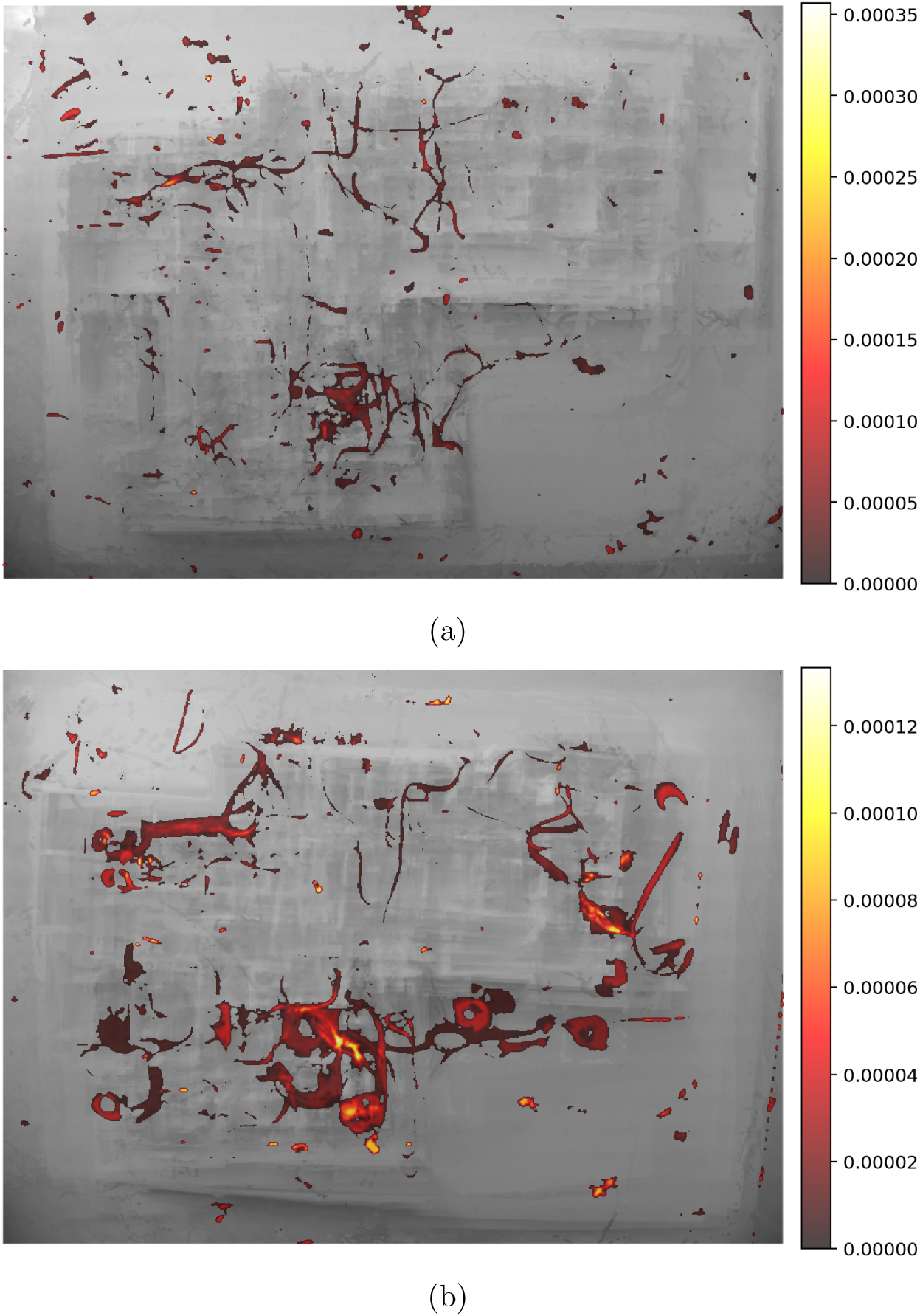
Probability occupancy map: (a) without food/attractants, (b) with food/attractants. Colour intensity represents the probability of worm occupancy at each location. Regions with higher values correspond to preferred corridors and frequently visited areas, whereas lower values indicate locations explored only occasionally.

The entropy map (Fig. 8a) of no-food explorations identifies regions associated with behavioural uncertainty. Elevated entropy values were observed near branching points and intersections where multiple routes were available. Lower entropy values characterized corridors that were traversed consistently once entered. When food attractants are present entropy remained elevated at major junctions but decreased along frequently used corridors (Fig. 8b). This pattern suggests that route selection occurred primarily at branching points, whereas movement became more predictable once a preferred corridor had been chosen.

**Figure 8:**
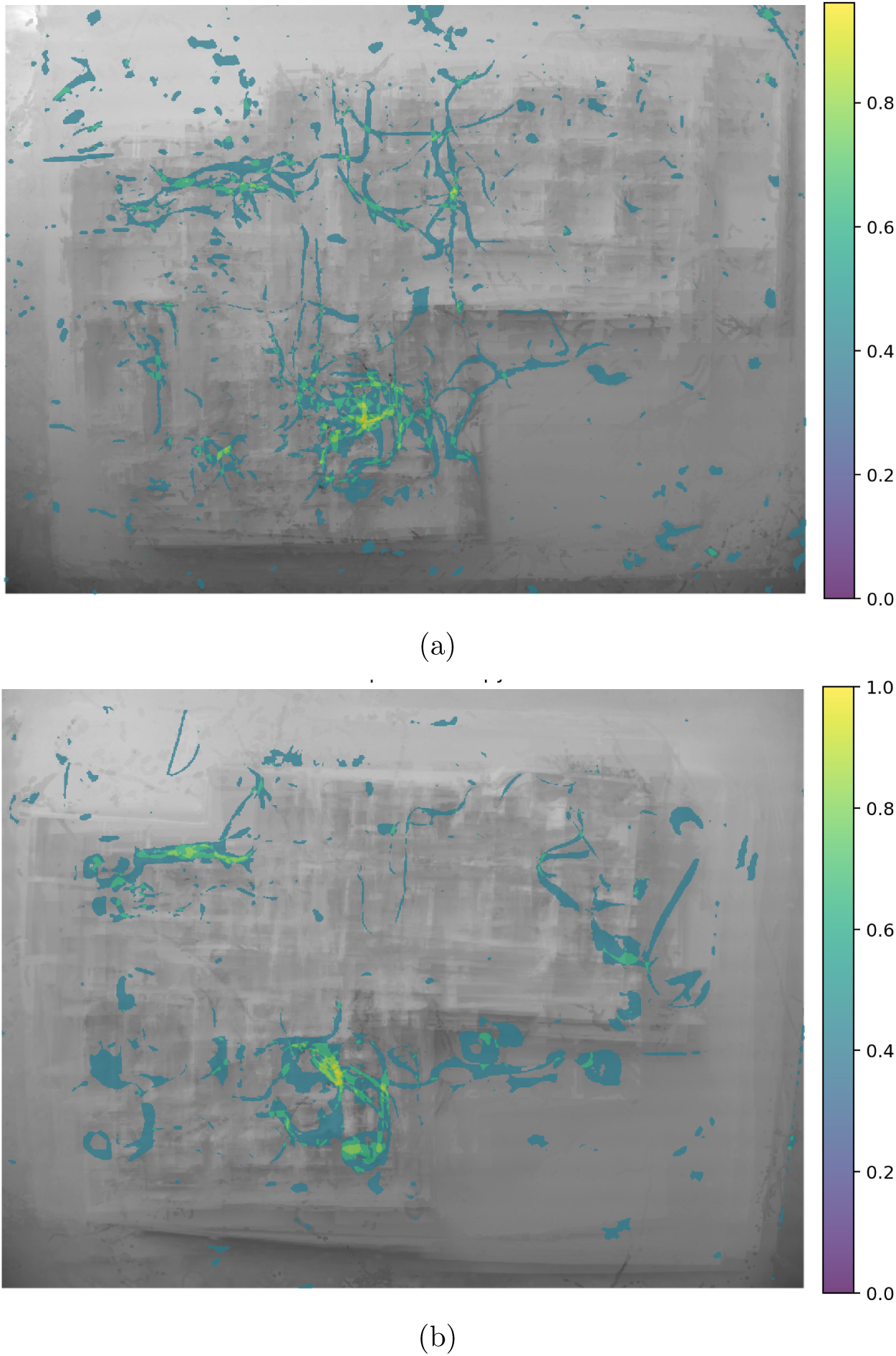
Spatial entropy map: (a) without food/attractants, (b) with food/attractants. Colour intensity represents Shannon entropy of visitation probability (bits).

The path consistency map (Fig. 9a) derived from experiments with worms exploring spaces without attractants measures the reproducibility of spatial usage across independent experiments. Several corridors displayed high consistency, indicating that worms repeatedly selected similar routes despite the absence of food attractants. Regions of low consistency correspond to areas explored only in a subset of experiments. The path consistency map derived from experiments where attractants were present demonstrated increased reproducibility of route usage compared with the no-food condition (Fig. 9b). Several corridors were repeatedly utilised across independent experiments, indicating convergence of navigation behaviour in the presence of an attractant.

**Figure 9:**
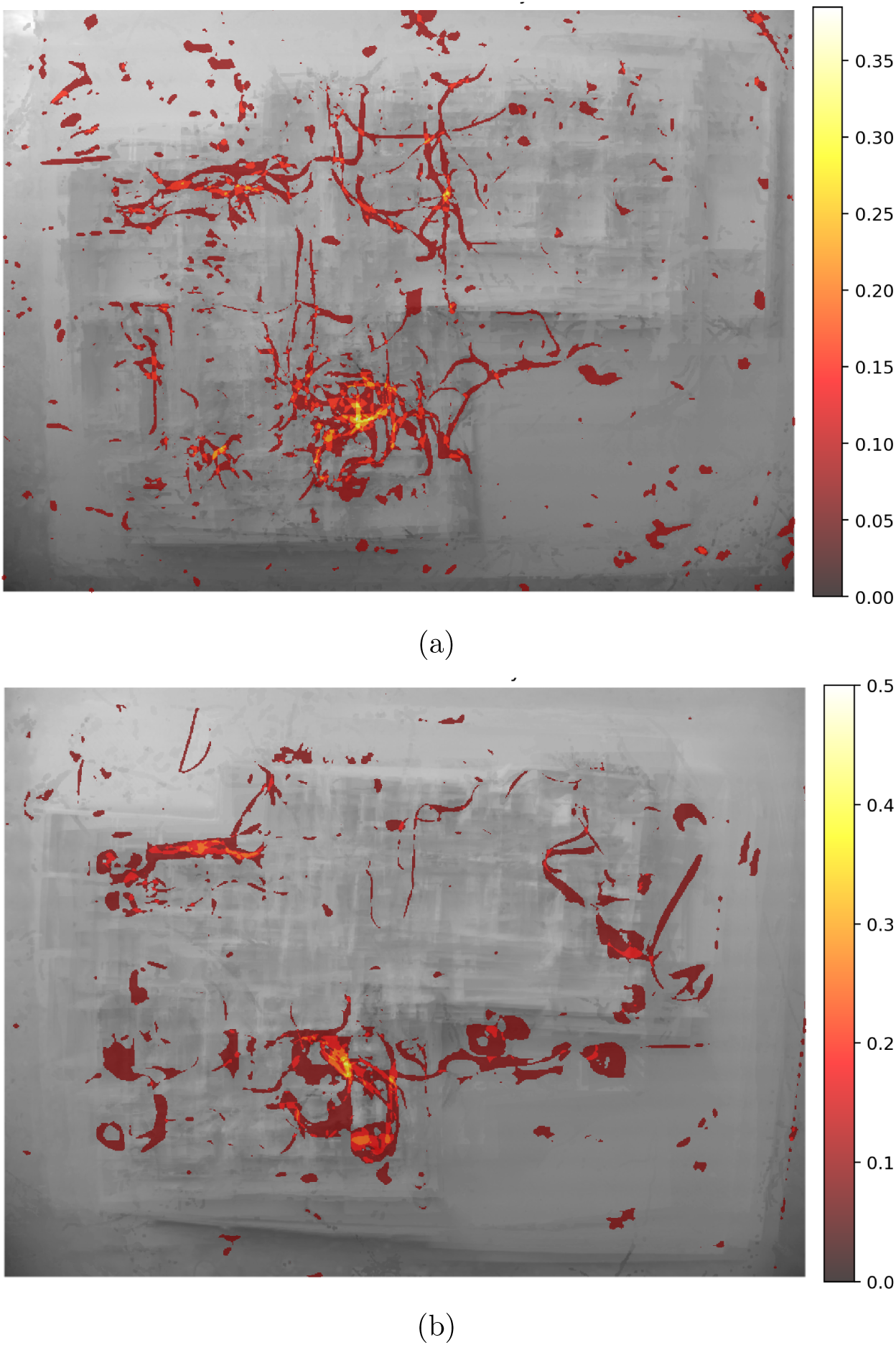
Path consistency map: (a) without food/attractants, (b) with food/attractants. Colour intensity represents the fraction of experiments in which a location was visited.

Comparison of the mean occupancy maps demonstrates that the presence of food altered spatial exploration patterns. Occupancy became concentrated in a smaller subset of corridors, whereas exploratory activity in peripheral regions decreased. The difference map, obtained by subtracting the mean occupancy map of the no-food condition from that of the food-attractant condition (Fig. 10), highlights regions whose usage changed in response to the attractant. Positive values identify corridors and rooms visited more frequently when food was present, whereas negative values indicate regions preferentially explored in the absence of food. Together, these results suggest a redistribution of exploratory activity towards routes associated with the food source and indicate that the attractant modified large-scale navigation patterns within the maze.

**Figure 10:**
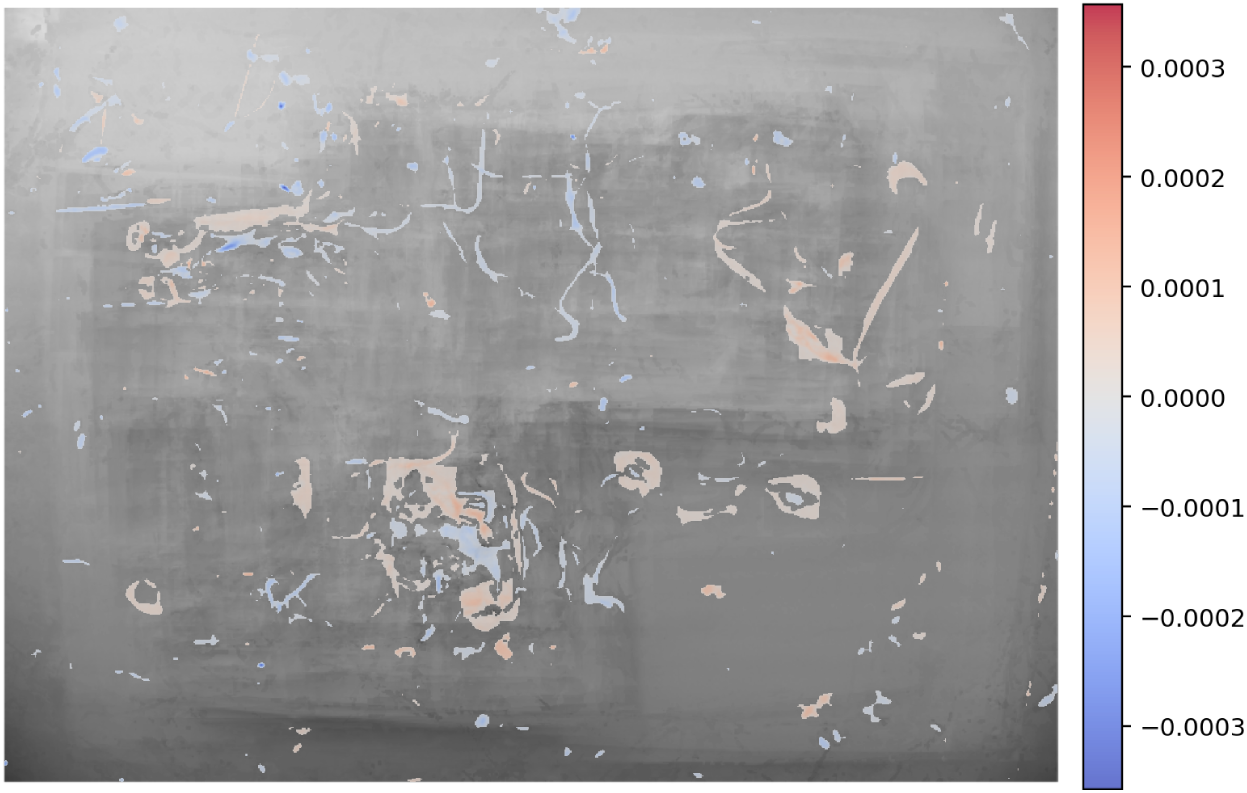
Difference map obtained by subtracting the mean occupancy map of the no-food condition from that of the food-attractant condition. Colour intensity represents the change in normalised occupancy probability at each location. Positive values indicate regions occupied more frequently in the presence of food, whereas negative values indicate regions preferentially explored in the absence of food. The map visualises how food attractants alter spatial exploration patterns and route selection within the maze.

The statistical maps reveal that worm navigation is neither uniformly random nor completely stereotyped. Exploration is organised around a reproducible network of preferred corridors, while behavioural variability is concentrated at a limited number of junctions. The presence of food further increases route reproducibility and redistributes occupancy towards a subset of corridors leading to the attractant.

## 4. Spatial Preferences Revealed by Worm Exploration

The occupancy maps generated from blackworm exploration experiments provide an unusual perspective on the spatial organisation of the historical floor plan of 10 Downing Street (Fig. 11). Unlike human occupants, the worms possess no prior knowledge of the building, no understanding of the functions of individual rooms, and no objective other than exploration of the environment. Consequently, the occupancy distributions may be interpreted as revealing which parts of the architectural structure are intrinsically attractive from the perspective of a simple exploring organism.

**Figure 11:**
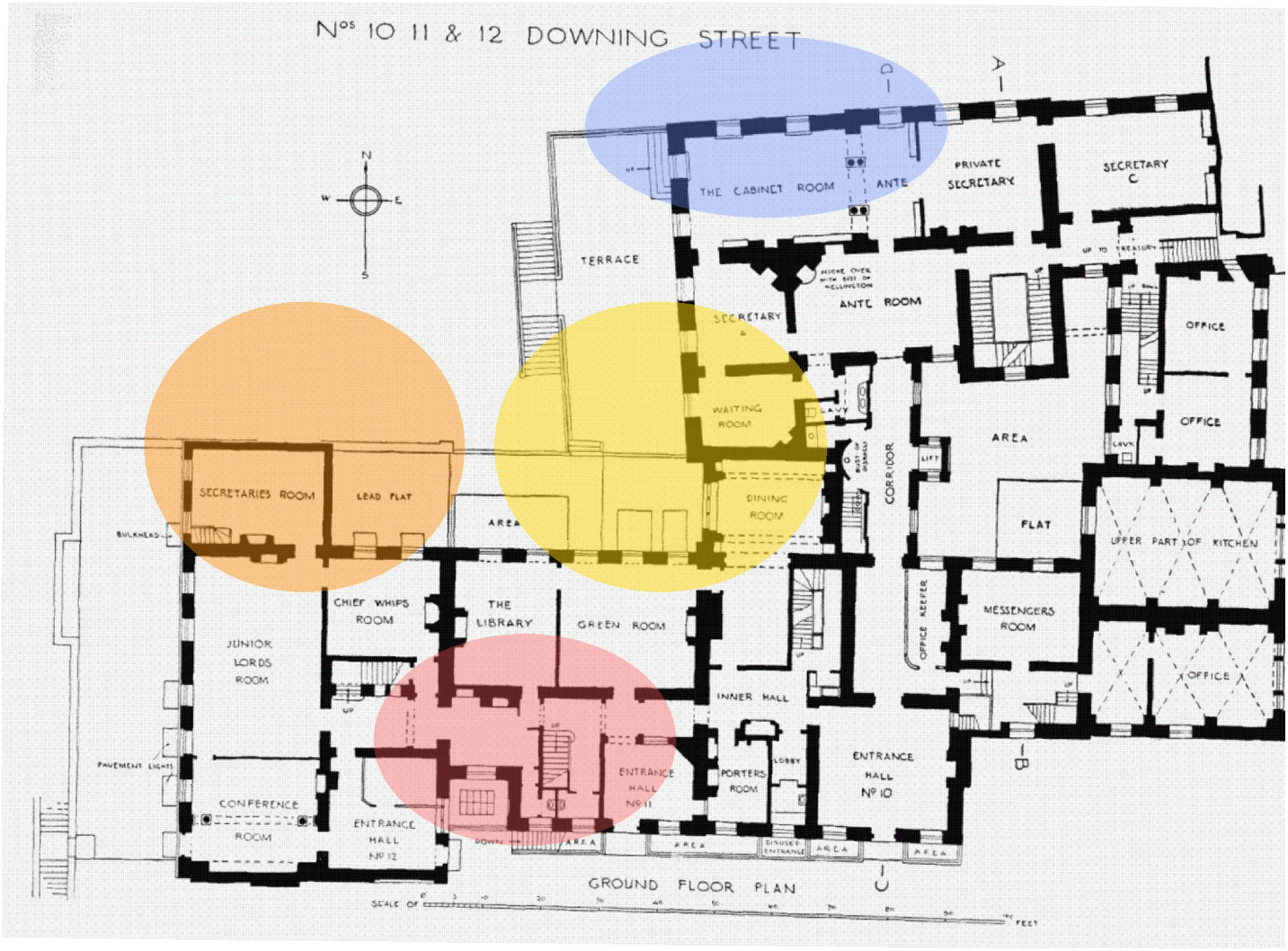
Approximate correspondence between occupancy hotspots observed in the exploration experiments and regions of the historical floor plan of 10 Downing Street. Coloured overlays indicate regions of elevated occupancy identified from the heatmap analysis: red denotes the principal exploration hotspot (highest occupancy), orange marks secondary hotspots with frequent visitation, yellow indicates moderately occupied transition zones, and blue highlights large rooms that exhibited comparatively low occupancy.

Inspection of the mean occupancy, probability occupancy, entropy, and path-consistency maps indicates that worms did not distribute their activity uniformly throughout the floor plan. Instead, exploration became concentrated in a relatively small number of regions that acted as centres of activity. The strongest occupancy hotspot was located in the geometrical centre of the building and corresponds approximately to the area occupied by the Library, Green Room, Inner Hall, and the connecting passages between these spaces (Fig. 11). This region consistently exhibited elevated occupancy probabilities and high path consistency across independent experiments, indicating that it formed the principal centre of exploration within the structure.

The prominence of this region is unsurprising from a topological perspective. The Library–Green Room–Inner Hall complex occupies a central position within the floor plan and provides access to multiple neighbouring rooms and corridors. Consequently, worms entering this area encounter numerous opportunities for further exploration. Rather than functioning as a terminal destination, the region acts as a hub linking several distinct parts of the building. The elevated occupancy therefore reflects not only prolonged residence but also repeated traversal by animals moving between different sectors of the environment.

A second region of elevated occupancy was observed in the western portion of the building, corresponding approximately to the Junior Lords Room, Chief Whip’s Room, and adjacent connecting corridors. This area forms another highly connected component of the architectural plan and appears repeatedly in the occupancy and path-consistency maps. Together with the central hub, it constitutes one of the principal foci of exploratory activity within the building.

In contrast, several large rooms exhibited relatively modest occupancy. These include the Conference Room, Cabinet Room, and Dining Room. Despite their substantial floor area, these spaces did not become dominant centres of activity. This observation suggests that room size alone does not determine attractiveness to exploring worms. Instead, occupancy appears to depend more strongly on spatial connectivity and accessibility. Regions that connect multiple routes attract repeated visits, whereas large but comparatively isolated rooms receive less sustained exploration.

The entropy maps provide additional insight into the organisation of activity. High-entropy regions are concentrated near transitions between chambers and corridors, where worms encounter alternative routes and behavioural outcomes become less predictable. Conversely, major transit corridors and frequently visited hubs exhibit lower entropy and higher path consistency, indicating reproducible use across experiments. The spatial separation between high-entropy decision points and low-entropy transit routes suggests that exploration is organised around a limited number of locations where route selection occurs.

The introduction of food modified these patterns but did not fundamentally alter them. Comparison of the food and no-food conditions revealed increased occupancy in parts of the central Library–Green Room–Inner Hall region and along corridors connecting peripheral areas with the centre of the structure. Importantly, the attractant did not create entirely new hotspots. Instead, it amplified occupancy within regions that were already frequently explored in the absence of food. Food therefore acts primarily as a modulator of exploration rather than as a determinant of spatial organisation.

Taken together, the occupancy distributions suggest that the most attractive locations for blackworms are not the largest rooms, nor necessarily those that would be considered the most important from a human perspective. Instead, worms preferentially occupy highly connected regions that maximise opportunities for further exploration. If one were to rank the locations of 10 Downing Street according to the collective preferences of exploring blackworms, the Library–Green Room–Inner Hall complex would emerge as the most desirable area of the building, followed by the interconnected rooms and corridors of the western wing. In contrast, large formal rooms such as the Cabinet Room appear less attractive than their size and architectural prominence might suggest.

Although the interpretation is necessarily playful, it highlights an important principle. The occupancy maps suggest that architectural attractiveness, at least from the perspective of a simple exploring organism, is determined more by connectivity than by size, status, or intended function. The analysis therefore provides an unusual biological perspective on the organisation of one of the most recognisable architectural spaces in the United Kingdom.

## 5. Discussion

The experiments demonstrate that freshwater blackworms exhibit non-random exploration of an architectural environment represented by a floor-plan template. Although the blackworms were introduced at the periphery of the structure and possessed no prior information about the environment, the occupancy maps reveal reproducible spatial patterns across independent trials. Mean occupancy, probability occupancy, path consistency, and entropy analyses collectively indicate that exploration was structured by the geometry of the environment rather than being uniformly distributed throughout the available space.

The occupancy maps show that worms repeatedly used specific corridors and chambers while other regions were explored less frequently. Variance maps indicate that some parts of the environment were visited consistently across experiments whereas others exhibited substantial trial-to-trial variability. The probability occupancy maps further demonstrate that a relatively small subset of the available space accounted for a disproportionately large fraction of total activity. Together these results suggest that environmental geometry influences movement decisions and constrains the distribution of exploratory behaviour.

The entropy analysis provides additional insight into exploration dynamics. Regions of low entropy correspond to locations that were either consistently visited or consistently avoided, whereas regions of high entropy represent locations where behavioural outcomes varied between experiments. The observed spatial heterogeneity of entropy indicates that exploration was neither completely deterministic nor entirely random. Instead, blackworm movement appears to emerge from interactions between intrinsic locomotory dynamics and local geometrical features of the environment.

The path consistency maps reveal that several routes were repeatedly utilised by worms across independent experiments. Such reproducibility is notable given the absence of visual guidance and the simplicity of the behavioural repertoire of the animals. The results suggest that collective properties of the environment, including corridor arrangement, chamber connectivity, and boundary configuration, can generate preferred pathways even in organisms with relatively simple nervous systems.

The present findings can be compared with earlier studies of spatial exploration by medicinal leeches in geometrically constrained environments [4, 1]. In experiments using both simplified corridor-and-room templates and floor plans of real buildings, leeches exhibited non-uniform exploration patterns strongly influenced by environmental geometry, with increased activity in regions containing numerous corners, junctions, and opportunities for tactile interaction. Similarly, the blackworms investigated here did not distribute their activity uniformly throughout the architectural template. Instead, occupancy maps revealed preferential use of particular corridors and chambers together with reproducible movement patterns across independent trials. These observations suggest that annelid exploration of structured environments is governed not only by random locomotion but also by interactions between body mechanics, tactile sensing, and the geometry of the surrounding space.

An important distinction between the two systems lies in the mode of locomotion. Leeches predominantly explore by crawling while maintaining frequent contact with boundaries and corners, producing strongly localised patterns of activity. Freshwater blackworms exhibit more flexible body deformations and can traverse open regions more readily. Consequently, the occupancy distributions observed in the present study are spatially broader than those reported for leeches. Nevertheless, both organisms demonstrate that relatively simple annelids can generate structured exploration patterns within architectural environments without relying on vision, spatial maps, or prior knowledge of the layout.

From a broader perspective, the experiments contribute to understanding how biological organisms interact with built environments. Human architectural spaces are typically designed with human perception and movement in mind, yet the present results show that even simple annelids respond systematically to architectural geometry. Such observations may prove useful for developing biologically inspired models of exploration, search, and navigation in unfamiliar environments. They may also inform the design of soft-bodied autonomous systems and bio-inspired robots intended to operate in confined or complex spaces.

Several limitations should be acknowledged. The present analysis is based on occupancy statistics derived from two-dimensional heatmaps and does not distinguish between specific behavioural states such as active exploration, resting, or local search. Furthermore, the experiments were conducted under controlled laboratory conditions using a single architectural layout. Future studies could compare multiple floor-plan geometries, quantify route-selection statistics, examine the influence of environmental complexity, and investigate collective exploration by groups of worms. In conclusion, freshwater blackworms exhibit reproducible and spatially structured exploration of an architectural environment. The statistical analyses reveal that environmental geometry shapes occupancy patterns, route usage, and behavioural variability. Together with previous studies on medicinal leeches, the present results indicate that architectural geometry alone is sufficient to influence the exploratory dynamics of simple annelids, suggesting general principles governing biological exploration of built environments.

## References

[1] Andrew Adamatzky. On exploration of geometrically constrained space by medicinal leeches hirudo verbana. Biosystems, 130:28–36, 2015.

[2] Andrew Adamatzky. Shortest path solvers. From software to wetware. Springer, 2018.

[3] Andrew Adamatzky. Videos of Freshwater Blackworms Exploring Template of 10 Downing Street [Data set]. Zenodo, 2026. URL: 10.5281/zenodo.20532175.

[4] Andrew Adamatzky and Georgios Ch Sirakoulis. Building exploration with leeches hirudo verbana. Biosystems, 134:48–55, 2015.

[5] Susanne Albers and Monika R Henzinger. Exploring unknown environments. In Proceedings of the twenty-ninth annual ACM symposium on Theory of computing, pages 416–425, 1997.

[6] Susanne Albers and Monika R Henzinger. Exploring unknown environments. SIAM Journal on Computing, 29(4):1164–1188, 2000.

[7] Madeleine Alcock, Jan M Wiener, and Doug Hardman. Searching in an unfamiliar environment: a phenomenologically informed experiment: Alcock et al. Phenomenology and the Cognitive Sciences, pages 1–21, 2024.

[8] Kristin Aleklett, Pelle Ohlsson, Martin Bengtsson, and Edith C Hammer. Fungal foraging behaviour and hyphal space exploration in micro-structured soil chips. The ISME journal, 15(6):1782–1793, 2021.

[9] Kristina Birchmeier, Lily Johnson-Ulrich, Joana Stein, and Sofia Forss. The role of umwelt in animal curiosity: A within and between species comparison of novelty exploration in mongooses. Anim Behav Cogn, 10(4):329–54, 2023.

[10] Francis DK Ching. Architecture: Form, space, and order. John Wiley & Sons, 2023.

[11] Arzu Çöltekin, Ian Lochhead, Marguerite Madden, Sidonie Christophe, Alexandre Devaux, Christopher Pettit, Oliver Lock, Shashwat Shukla, Lukáš Herman, Zdeněk Stachoň, et al. Extended reality in spatial sciences: A review of research challenges and future directions. ISPRS International Journal of Geo-Information, 9(7):439, 2020.

[12] R Dermott and M Munawar. A simple and sensitive assay for evaluation of sediment toxicity using lumbriculus variegatus (müller). Hydrobiologia, 235(1):407– 414, 1992.

[13] Noah Fierer. Microbial biogeography: patterns in microbial diversity across space and time. Accessing uncultivated microorganisms: from the environment to organisms and genomes and back, pages 95–115, 2008.

[14] Robert N Hughes. Intrinsic exploration in animals: motives and measurement. Behavioural Processes, 41(3):213–226, 1997.

[15] Ming-Chuan Hung, Ching-Yuan Lin, and Gary Li-Kai Hsiao. Virtual reality in building evacuation: A review. Fire, 8(2):80, 2025.

[16] Alban Janson and Florian Tigges. Fundamental concepts of architecture: The vocabulary of spatial situations. Walter de Gruyter, 2014.

[17] PF Landrum, ML Gedeon, GA Burton, MS Greenberg, and CD Rowland. Biological responses of lumbriculus variegatus exposed to fluoranthene-spiked sediment. Archives of environmental contamination and toxicology, 42(3):292–302, 2002.

[18] Denise L Lawrence and Setha M Low. The built environment and spatial form. Annual review of anthropology, pages 453–505, 1990.

[19] Anna Marshall-Baker. Unfamiliar environments. Journal of Interior Design, 19(2):1–1, 1993.

[20] Saeid Nahavandi, Roohallah Alizadehsani, Darius Nahavandi, Shady Mohamed, Navid Mohajer, Mohammad Rokonuzzaman, and Ibrahim Hossain. A comprehensive review on autonomous navigation. ACM Computing Surveys, 57(9):1– 67, 2025.

[21] Md AK Niloy, Anika Shama, Ripon K Chakrabortty, Michael J Ryan, Faisal R Badal, Zinat Tasneem, Md H Ahamed, Sumaya I Moyeen, Sajal K Das, Md F Ali, et al. Critical design and control issues of indoor autonomous mobile robots: A review. Ieee Access, 9:35338–35370, 2021.

[22] Inna Nybom, David Werner, Matti T Leppanen, George Siavalas, Kimon Christanis, Hrissi K Karapanagioti, Jussi VK Kukkonen, and Jarkko Akkanen. Responses of lumbriculus variegatus to activated carbon amendments in uncontaminated sediments. Environmental science & technology, 46(23):12895–12903, 2012.

23. Michael Parker Pearson and Colin Richards. Architecture and order: spatial representation and archaeology. In Architecture and Order, pages 47–79. Routledge, 2003.

[24] James C Russell, Angus JC McMorland, and Jamie WB MacKay. Exploratory behaviour of colonizing rats in novel environments. Animal Behaviour, 79(1):159–164, 2010.

[25] Amy B Ryan and Nancy L Elwess. A new approach in examining the influence of drugs on pulsation rates in blackworms (” lumbriculus variegatus”). Bioscene: Journal of College Biology Teaching, 43(2):38–43, 2017.

[26] AM Sardo and AMVM Soares. Can behavioural responses of lumbriculus variegatus (oligochaeta) assess sediment toxicity? a case study with sediments exposed to acid mine drainage. Environmental pollution, 158(2):636–640, 2010.

[27] Aidan Seeley. An old worm with new tricks? the applications for lumbriculus variegatus as an invertebrate model for education. Current Opinion in Physiology, page 100928, 2026.

[28] Philip Mark Williams. Feeding behaviour of lumbriculus variegatus as an ecological indicator of in situ sediment contamination. 2005.

